# Discovery of BRD1535 as a novel EfpA inhibitor and molecular insight into its mechanism of inhibition in *Mycobacterium tuberculosis*

**DOI:** 10.64898/2026.12.10.773018

**Authors:** Nitesh Kumar Khandelwal, Devin J. Seka, Rebecca J Ulrich, Austin N. Bond, James E. Gomez, Diana K Hunt, Sree Ganesh Balasubramani, Ignacia Echeverria, Meghna Gupta, Deborah T. Hung, Robert M. Stroud

## Abstract

Tuberculosis remains a leading cause of death from a single infectious agent, and new small molecules directed against *Mycobacterium tuberculosis* (*Mtb*) are urgently needed. Chemical-genetic interaction profiling using the PROSPECT (PRimary Screening Of Strains to Prioritize Expanded Chemistry and Targets) platform, combined with Perturbagen Class (PCL) analysis of PROSPECT signatures, provides a systematic route to identifying novel chemical scaffolds against established targets, with mechanism of action (MOA) encoded within the profiles. Here we applied this approach to identify BRD1535, a 4-amino 5-azaindole and novel inhibitor of the essential membrane transporter EfpA in *Mtb*. Using genetic, biochemical, and structural approaches, we confirmed EfpA as the cellular target of BRD1535. We further defined the mechanism of inhibition and determined a 3.1 Å cryo-EM structure of the BRD1535–EfpA complex, revealing that BRD1535 binds within the outer vestibule of the transporter, thereby blocking the substrate translocation path to the extracellular side. This structure provides a molecular explanation for BRD1535 recognition and inhibition of EfpA and distinguishes its binding mode from that of previously described EfpA inhibitors. Together, these findings expand the chemical space available for targeting EfpA and illustrate how chemical-genetic profiling, integrated with structural biology, can accelerate the discovery and mechanistic characterization of new antibacterial agents against essential novel bacterial targets.

**Significance statement:** Tuberculosis, caused by *Mycobacterium tuberculosis*, remains a major global health threat that led to an estimated 1.23 million deaths in 2024. Effective antibiotics exist, but therapy is still lengthy: about 4 months for drug-susceptible tuberculosis and up to 6 months for drug-resistant forms. New drugs are therefore urgently needed that can shorten treatment, retain activity against resistant strains, and create additional barriers to the emergence of resistance. In this study, we applied Perturbagen Class analysis to identify BRD1535 as a novel inhibitor of EfpA, an essential *M. tuberculosis* membrane protein, and determined its mechanism of inhibition by cryo-EM structural analysis.

## Introduction

Tuberculosis (TB), caused by *Mycobacterium tuberculosis* (*Mtb*), continues to impose a substantial global health burden, causing an estimated 1.23 million deaths in 2024 (1). Although effective antibiotic regimens are available, treatment remains protracted, with current courses lasting approximately 4 months for drug-susceptible TB and 6 months for drug-resistant disease (2, 3). The therapeutic landscape has also changed slowly. Apart from newer agents such as bedaquiline and pretomanid, which have expanded treatment options for drug-resistant TB (4), many drugs that remain central to TB therapy originated from discoveries made more than half a century ago (5–7). The continued dependence on these established antibiotics highlights the difficulty of discovering and developing compounds with new mechanisms of action against *Mtb*. There is an urgent need for antibiotics that can reduce treatment duration, maintain efficacy against resistant organisms, and provide new barriers to the development of resistance. Strategies capable of rapidly connecting chemical activity with specific bacterial targets could substantially accelerate the discovery and development of such therapeutics.

We previously developed PROSPECT (PRimary Screening Of Strains to Prioritize Expanded Chemistry and Targets) as a chemical-genetic framework for linking small-molecule activity to a predicted molecular mechanism (8). PROSPECT screens compounds against a pooled collection of *Mtb* hypomorph strains, each with reduced levels of a different essential protein target. Chemical-genetic interaction (CGI) profiles describing the activity of molecules across this pool of ∼500 essential Mtb hypomorphs enable compounds to be prioritized based on their effects on specific cellular pathways or targets. This approach has led to the identification of inhibitors that target several essential *Mtb* proteins, including EfpA (8, 9), Pks13 (10), and QcrB (11). Perturbagen Class (PCL) analysis of CGI profiles further enables mechanism of action (MOA) prediction in a reference-based manner by comparison with CGI profiles of known antibiotics with established MOAs. Rather than relying on strong phenotypes in individual hypomorphs, PCL analysis uses the broader pattern of genetic interactions as a molecular signature to infer compound MOA based on its correlation with the profiles of known compounds (11).

EfpA is an essential membrane transporter of *Mtb*, and its inhibition has emerged as a promising avenue for antibiotic development. PROSPECT had previously identified two chemically distinct EfpA inhibitors, BRD-8000.3 (8) and BRD-9327 (9), which inhibit EfpA-mediated efflux through distinct binding sites. BRD-8000.3 occupies a hydrophobic tunnel near the lipid bilayer, whereas BRD-9327 binds in the outer vestibule. They thus exhibit synergistic activity and complementary resistance profiles. These studies demonstrated that chemical-genetic profiling can uncover distinct classes of inhibitors for the same target.

In this study, we applied PCL analysis to predict an additional EfpA inhibitor with the discovery of BRD1535. We confirmed that EfpA is indeed the cellular target of BRD1535 and determined the cryo-EM structure of the BRD1535–EfpA complex at 3.1 Å resolution, which reveals its binding site and mechanism of inhibition. While the structural basis for the recognition and inhibition of EfpA is similar to that of BRD-9327, BRD1535 is more potent than BRD-9327, with activity against both wild-type *Mtb* and *Mycobacterium marinum*. These results show that chemical-genetic profiling combined with structural biology can expand the chemical space available for targeting essential bacterial proteins.

## Results

### Chemical-genetic profiling identifies BRD1535 as an EfpA inhibitor

Previously, we screened a 50,000-compound library using PROSPECT against a collection of *Mtb* hypomorphs (8) and identified BRD-8000.3 (8) and BRD-9327 (9) as inhibitors of the novel target EfpA. We now applied reference-based PCL analysis to predict additional EfpA inhibitors from the original screen (11) and identified 2-(2-methoxyphenyl)-N-(3-methoxyphenyl)-1-methyl-1H-pyrrolo[3,2-c]pyridin-4-amine (BRD1535) as a putative EfpA inhibitor based on its CGI profile (**Table 1**, **Fig. 1A**, **1B**). The CGI profile of BRD1535 at both 12.5 and 25 µM was significantly correlated with the profiles of BRD-8000.3 and its structural analogs, suggesting a shared mechanism of action. Supporting this prediction, BRD1535 showed a >20-fold decrease in MIC in the hypomorph strain corresponding to EfpA depletion compared to wildptype Mtb H37Rv, consistent with the shifts observed for the known EfpA inhibitors BRD-8000.3 and BRD-9327 (**Fig. 1C**).

**Figure 1.**
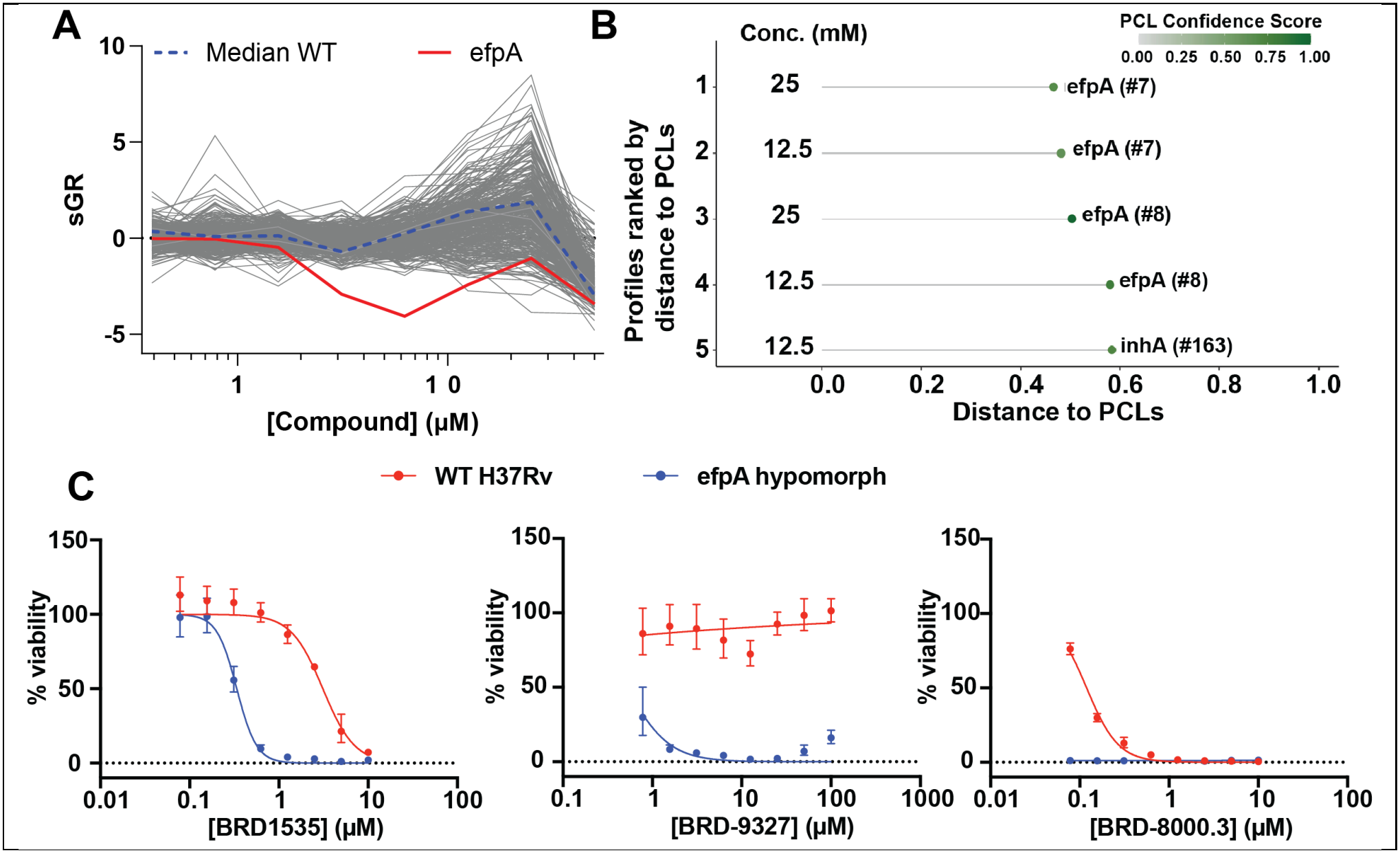
Identification of BRD1535 as a novel EfpA inhibitor. **(A)** Dose-response PROSPECT screening data showing the standardized growth rate of 340 strains (gray lines) in response to treatment with BRD1535. Median growth of 7 unique barcoded wild-type (WT) H37Rv clones is highlighted in dashed blue line and the H37Rv *efpA* hypomorph is the solid red line. **(B)** Pertubagen Class (PCL) analysis of dose-response CGI profile data for BRD1535. The top 5 predictions are based on the product of distance to the PCL cluster (closer distance = greater median Pearson correlation) x PCL confidence score (11). Confidence score of PCL match is denoted by the shade of green, with darker green colors meaning higher confidence PCL call. The top 4 highest confidence PCL calls for BRD1535 predict EfpA, with clusters #7 and #8 denoting different clusters composed of BRD 8000.3 and structurally similar analogs. **(C)** Activity of BRD1535 in demultiplexed MIC assays demonstrates hypersensitivity to the Mtb *efpA* hypomorph, consistent with previously identified EfpA inhibitors BRD-9327 and BRD-8000.3. MICs were performed in triplicate in 7H9 supplemented with 10% v/v OADC, 10mM NaOAc, and 0.05% v/v Tween-80. Plates incubated at 37 °C for 7-10 days (WT) or 14 days (*efpA* hypomorph).

**Table 1.** Known EfpA inhibitors (BRD-8000.3 and BRD-9327), BRD1535, and structural analogs of BRD1535. Confidence scores predicting likelihood of compound targeting EfpA based on PCL analysis, and minimum inhibitory concentrations in wild-type *Mtb* and the EfpA hypomorph. (Because BRD-8000.3 and BRD-9327 were used in the reference set for PCL analysis for EfpA inhibitors, a PCL confidence score was not calculated; NA not applicable.)

| *Name* | *Structure* | *EfpA PCL confidence score* | *MIC WT (µM)* | *MIC efpA (µM)* |
|---|---|---|---|---|
| BRD-8000.3 |  | NA | 1.11 | < 0.0781 |
| BRD-9327 |  | NA | >100 | 1.73 |
| BRD1535 |  | 1.0 | 13.6 | 0.593 |
| BRD1535-2 |  | 1.0 | 12.1 | < 0.391 |
| BRD1535-3 |  | 1.0 | 12.2 | < 0.391 |
| BRD1535-4 |  | 0.12 | 7.40 | 9.06 |
| BRD1535-5 |  | 0.08 | 5.5 | 4.07 |
| BRD1535-6 |  | 0.06 | 14.6 | 9.50 |

We performed a chemical scaffold-based similarity search for other active compounds sharing the BRD1535 4-amino-5-azaindole core. We identified five additional molecules (BRD1535-2 through 6); interestingly, despite the strong structural similarity among all molecules, PCL analysis only predicted 1535-2 and 1535-3 to target EfpA, with 1535-4, -5, and -6 having CGI profiles suggesting other MOAs. To validate these predictions, we measured their activities against wild-type Mtb and the EfpA hypomorph. Indeed, 1535-2 and 1535-3 showed significant hypersensitization of the EfpA hypomorph relative to wild-type, consistent with their being EfpA inhibitors, while the activities of 1535-4, -5, and -6, which were not predicted to target EfpA by PCL analysis, were unaffected by EfpA depletion, suggesting alternative targets (**Table 1**).

### BRD1535 directly binds EfpA

To determine whether BRD1535 directly interacts with EfpA, we performed microscale thermophoresis (MST) using purified EfpA (***SI Appendix,* Fig. S1)** labeled with Red-Tris-NTA fluorescent dye. MST traces obtained with 100 nM labeled EfpA showed concentration-dependent changes in thermophoretic mobility upon titration with BRD1535 over a range of 5 µM to 175 µM (**Fig. 2A**), indicating direct binding of the compound to EfpA. Fitting of the resulting dose-response curve using the Hill model yielded an apparent dissociation constant (K_D_) of 44.95 ± 1.94 µM (**Fig. 2B**). BRD-9327 also exhibited relatively weak binding to EfpA, with a K_D_ of 64.5 ± 0.61 µM (***SI Appendix*, Fig. S2**), whereas BRD8000.3 showed substantially higher binding affinity, with a K_D_ of 179 ± 32 nM (12), compared with BRD1535. The relative binding affinities of these compounds were also reflected in their MIC values (**Table 1**).

**Figure 2.**
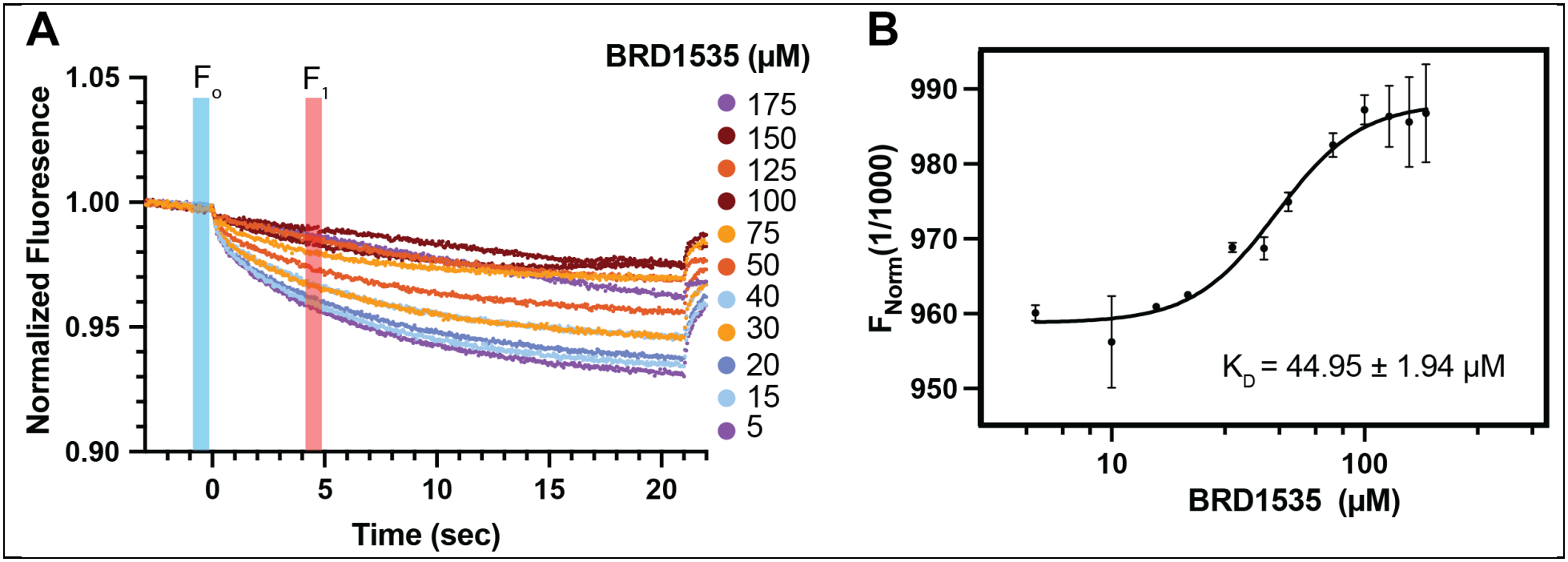
Microscale thermophoresis (MST) binding assay of BRD1535 to purified EfpA. **(A)** MST trace for 100 nM Red-Tris-NTA-labeled EfpA in the presence of increasing concentrations of BRD1535 from 5 μM to 175 μM. **(B)** Dose response binding curve for the BRD1535 fit with the Hill Model. Data represents the mean ± SD of three titrations (n = 3).

### Cryo-EM structure of *Mtb* EfpA reveals BRD1535 binding within the central transport pathway

To determine the mode of binding of BRD1535, we sought to determine the structure of EfpA in complex with BRD1535 using cryoEM. We leveraged our established *Escherichia coli* expression system and BRIL fiducial marker approach (12). *Mtb* EfpA is a 55.58 kDa membrane protein containing 14 transmembrane helices (TM) without any significant extracellular regions. The first 48 residues were substituted with BRIL following our prior methodology (12), and the modified protein was purified (see Methods and Materials section). The BRIL-tagged construct was combined with anti-BRIL Fab and anti-Fab nanobody (Nb) at a 1:1.5:2 molar ratio, and the purified three-component assembly (**SI Appendix. Fig. S1**) was incubated with 200 μM BRD1535 prior to vitrification.

Our structural analysis shows that the BRD1535 bound form of EfpA forms a symmetrical antiparallel dimer within the lipid bilayer, with both monomers in an occluded outward-facing state, at 3.1 Å resolution, similar to that observed in the previous apo structure (12) with Cα RMSD (Root-Mean-Square Deviation) value of 0.399 Å (**Fig. 3A** and ***SI Appendix,* Fig. S3**). Each monomer contains 14 transmembrane α-helices arranged into N- and C-terminal domains connected by a hinge segment (**Fig. 3B–C** and ***SI Appendix,* Fig. S4**). Clear density for BRD1535 appears in both monomers, alongside three phosphatidylglycerol molecules (PG1–PG3) as were previously observed in our other EfpA structures, indicating that both the inhibitor and specific membrane lipids interact with the protein. (**Fig. 3A–B**). BRD1535 binds within a pocket in the extracellular vestibule, oriented with its longitudinal axis aligned along the membrane plane (**Fig. 3C**). Examining the structure from the intracellular side shows BRD1535 bound at the transporter’s center (**Fig. 3D**). The ligand is surrounded by a cluster of transmembrane helices, primarily TM1, TM5, TM9, and TM10, positioning it directly within the central transport pathway (**Fig. 4A**). This arrangement places BRD1535 in an ideal location to obstruct substrate movement and potentially limit the conformational flexibility required for alternating access.

**Figure 3.**
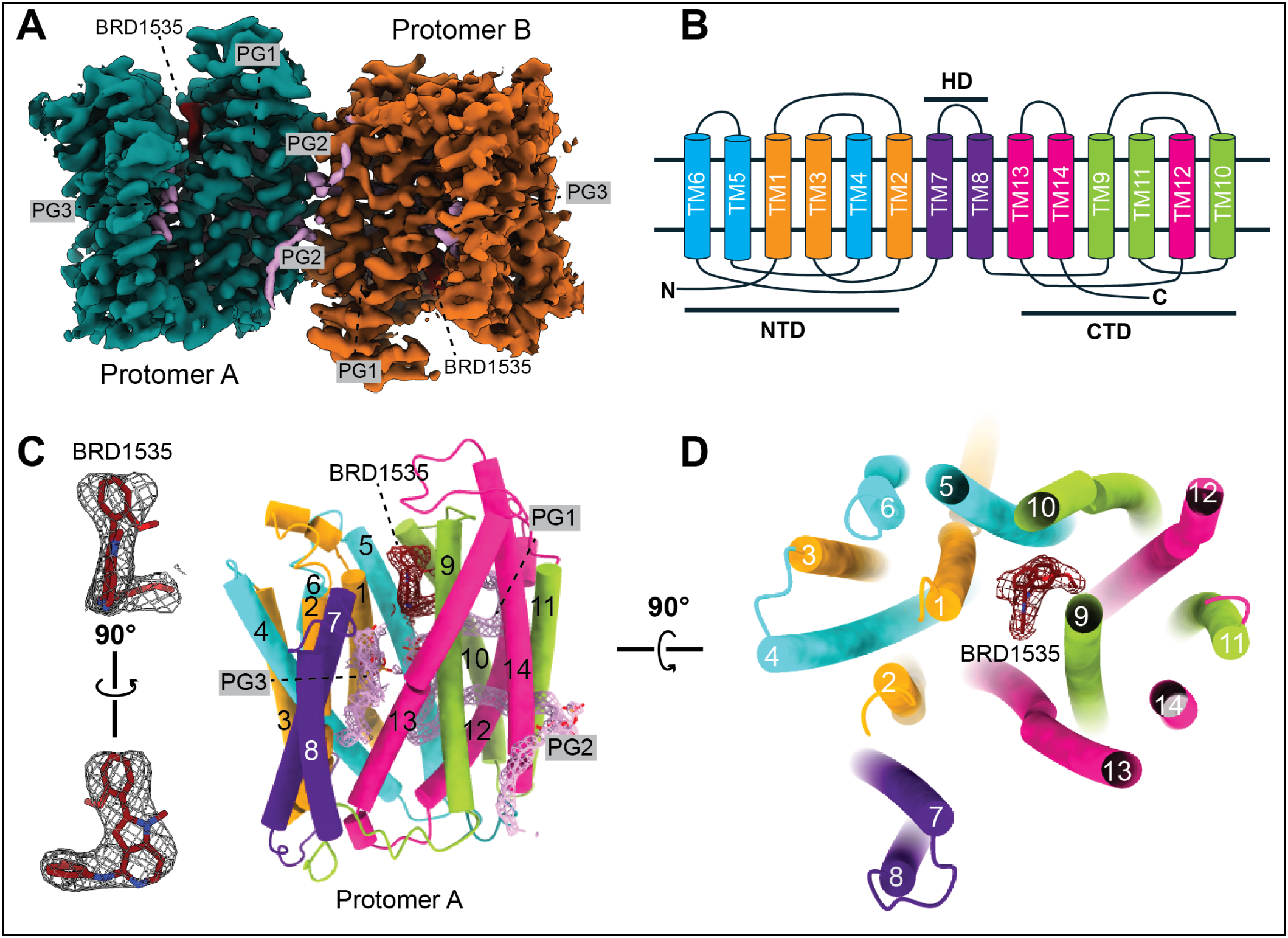
Overall structure of BRD1535 bound EfpA. **(A)** Cryo-EM map reconstruction of the EfpA homodimer shown in surface representation, with monomer A (teal) and monomer B (orange). Two BRD1535 molecule densities (maroon), and associated phosphatidylglycerol (PG1–PG3) lipid densities are indicated (pink). **(B)** Topology diagram of the EfpA protomer illustrating the arrangement of the 14 transmembrane helices. Helices are color-coded to match the structural models in panels B. The N-terminal domain (NTD), C-terminal domain (CTD), hinge region domain (HD), and the positions of the N- and C-termini are indicated. **(C)** Tertiary structure of EfpA monomer A with BRD1535 (maroon) bound. Associated phosphatidylglycerol lipids (PG1–PG3) are shown in pink (right). The corresponding cryo-EM density for BRD1535 is displayed as a mesh, contoured to confirm ligand placement (left). **(D)** Cytoplasmic view of Protomer A rotated by 90° relative to panel B, highlighting the spatial arrangement of transmembrane helices around the BRD1535 binding site. The inhibitor density is shown as a mesh at the center of the helical bundle (TM1, 5, 9 and 10), emphasizing its interactions within the transport pathway.

**Figure 4.**
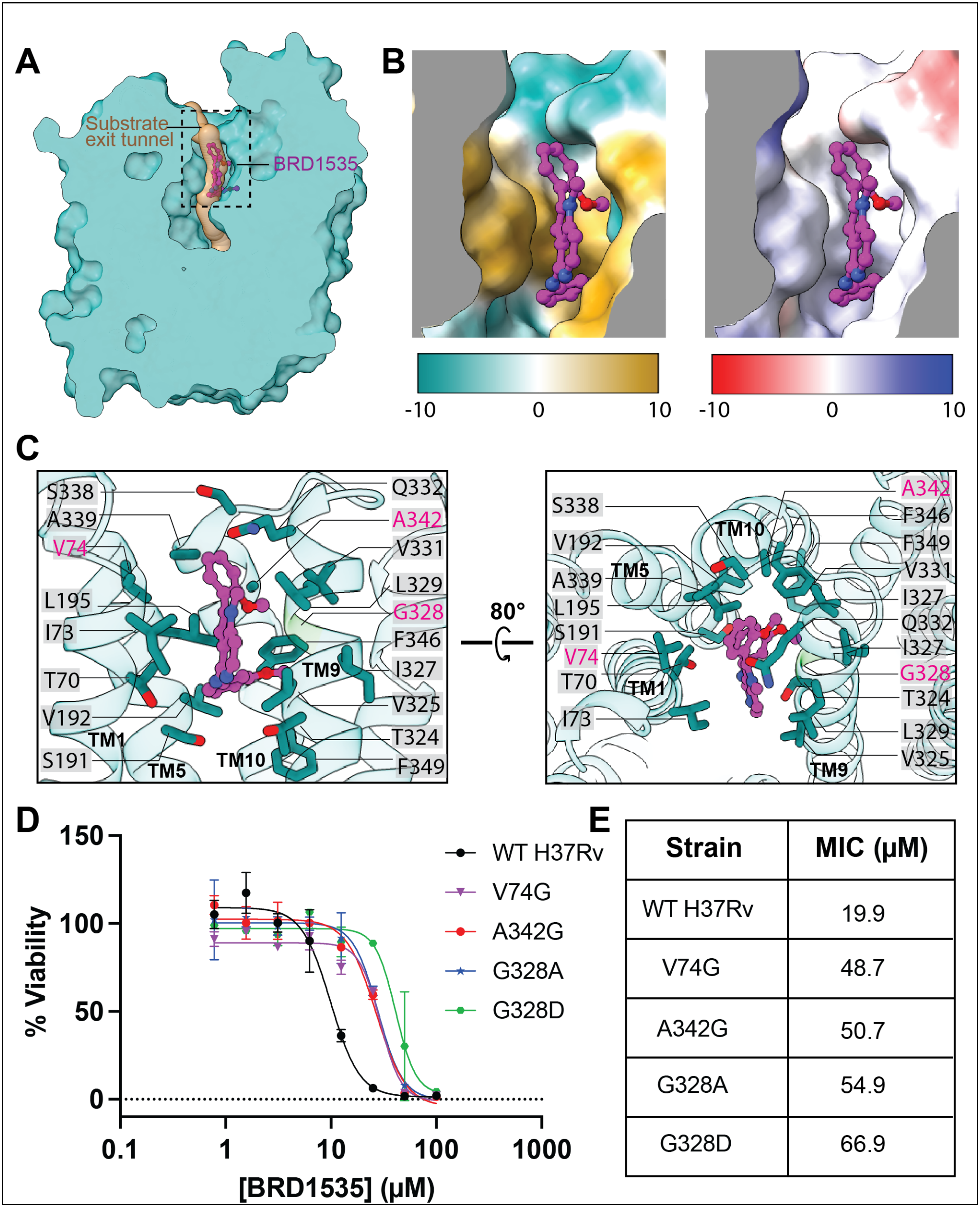
**Molecular basis of BRD1535 interaction with EfpA**. **(A)** Cross-sectional view of the EfpA protomer highlighting the substrate exit tunnel (orange) blocked by the inhibitor BRD1535 (magenta). The protein surface is shown in teal, illustrating the location of BRD1535 relative to the transport pathway. **(B)** Close-up surface representations of the BRD1535 binding pocket colored by electrostatic potential (right; red to blue) and by hydrophobicity (left; brown to cyan), demonstrating the complementary physicochemical environment accommodating BRD1535. **(C)** Close-up views of the BRD1535 binding site showing key interacting residues (sticks) and BRD1535 (maroon). Structures are rotated by 80° to illustrate pocket geometry and residue orientation. Color by atom Nitrogen (blue), oxygen (red). Amino acid residues conferring resistance to BRD1535 are highlighted in pink. **(D)** Dose–response curves showing growth assessment of BRD1535 against EfpA mutants in *Mtb* raised against BRD series. **(E)** The MIC values obtained from the dose–response curves.

### Structural and genetic analyses identify critical interactions between BRD1535 and amino acid residues lining the exit tunnel of EfpA

Based on the cryo-EM structure, BRD1535 occupies a distinct binding pocket located within the substrate exit tunnel of the EfpA protomer, effectively occluding the transport pathway (**Fig. 4A**). Surface representations of the binding pocket reveal strong physicochemical complementarity between BRD1535 and the surrounding protein environment. Hydrophobic surface mapping indicates that BRD1535 is embedded within a predominantly nonpolar cavity (**Fig. 4B left panel**) while electrostatic potential analysis highlights localized polar regions that align with heteroatoms of BRD1535 (**Fig. 4B right panel**). Specific side chains forming the BRD1535 binding pocket were identified using the refined cryo-EM model (**Fig. 4C**) and further validated by MD simulations (***SI Appendix,* Fig. S5**).

Within the EfpA exit tunnel, BRD1535 makes a number of critical contacts, coordinated by hydrophobic residues (I73, V74, V192, L195, V325, I327, L329, V331, A339, A342, F346 and F349) and polar residues (T70, S191, T324, G328 and S338), which define the geometry of the tunnel-facing cavity and orient BRD1535 along the transport axis. The residues lining the top of the substrate exit tunnel constrain the ligand within the pocket, providing a structural basis for effective tunnel occlusion (**Fig. 4C**).

Genetic analysis of point mutations that confer resistance to BRD1535 are consistent with the structural evidence for the binding mode within the substrate exit tunnel. We identified four amino acid substitutions that significantly increased the MIC in wild-type *Mtb* using *de novo* mutant selection and next generation sequencing. All four mutants (V74G, A342G, G328A, G328D) exhibited 5- to 6-fold increases in BRD1535 MIC compared to WT *Mtb* (**Fig. 4D–E**). Structural mapping against our BRD1535 bound EfpA structure demonstrated that all substitutions cluster within the ligand-binding pocket, positioning them to directly compromise BRD1535 interaction. Structural analysis revealed that the V74G and A342G mutations abolish key hydrophobic interactions with BRD1535, whereas the G328D introduces a larger side chain that is incompatible with binding while G328A reduces space and dynamics in this tightly packed region.

### BRD1535 and BRD-9327 bind overlapping sites in EfpA through distinct interactions

Previous structural studies identified distinct binding sites for BRD-8000.3 and BRD-9327 within EfpA, with BRD-8000.3 occupying an intramembrane tunnel and BRD-9327 binding near the extracellular exit pathway (12). The cryo-EM structure revealed that BRD1535 occupies the EfpA substrate exit tunnel at a site that partially overlaps the BRD-9327 binding pocket (**Fig. 5A**) (12). Consistent with this overlap, the EfpA G328D substitution that we had identified as conferring resistance to BRD1535 was previously identified as conferring resistance to BRD-9327 (12)

**Figure 5.**
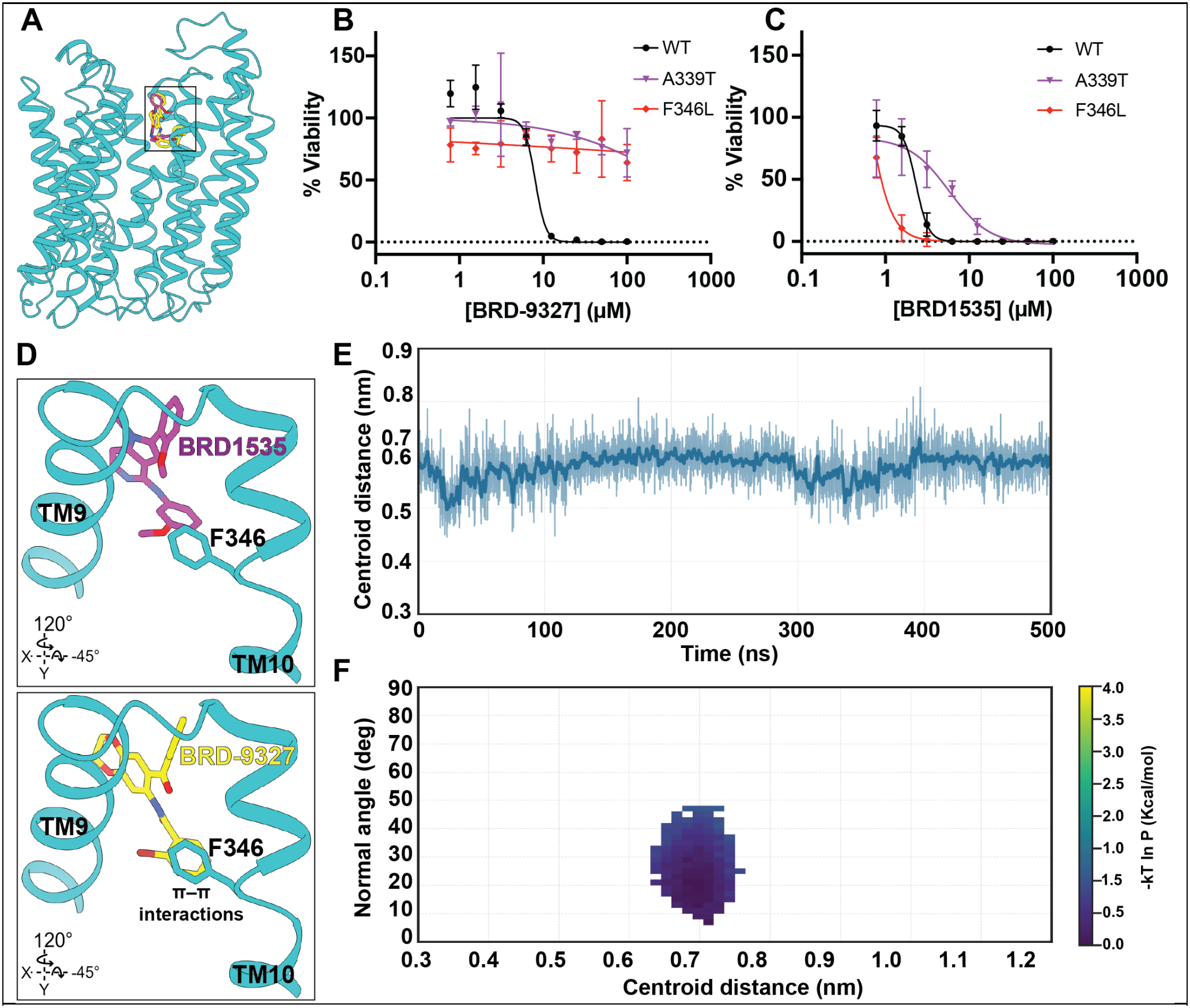
BRD1535 and BRD-9327 interactions with EfpA. **(A)** Structural model showing the transmembrane architecture of the transporter, with the ligand-binding region and residues A339 and F346 highlighted. **(B, C)** Dose–response analysis of BRD-9327 (B) or BRD1535 (C) for the wild-type (WT; black), A339T (magenta), and F346L (red) variants in *M. marinum* strains. Data are presented as mean ± SD. **(D)** Close-up view of the BRD1535 binding (upper panel) and BRD-9327 (lower panel) and its interactions with F346 within the TM10 region. **(E)** Time evolution of the centroid-to-centroid distance between the F346 phenyl ring and the BRD1535 aromatic ring exhibiting the closest approach to F346 during three independent 500-ns production MD simulations. Solid lines represent running averages. **(F)** Two-dimensional PMF-like landscape for the same aromatic ring pair as a function of centroid-to-centroid distance and interplanar angle.

To further investigate the degree to which the two compounds share key binding interactions, we tested BRD1535 against other *M. marinum* strains that we had previously identified as harboring BRD-9327 resistance-conferring substitutions A339T and F346L (**Fig. 5B–C**). (Resistance to BRD-9327 was previously generated in *M. marinum* because BRD-9327 has limited activity against wild-type *Mtb.)* (**Fig. 5B–C**). BRD1535 retains activity against the EfpA F346L mutant but loses activity against the A339T mutant, suggesting that the two compounds engage EfpA through partially distinct interactions.

This differential effect of F346L on BRD1535 and BRD-9327 activity is consistent with structural differences in how the two compounds interact with this residue. Our previous molecular dynamics simulations showed that BRD-9327 forms persistent aromatic contact with F346, with π–π geometry present for 44% of the 500 ns trajectory (12). Substitution of F346 with leucine disrupts this interaction (**Fig. 5D**, lower panel). In contrast, the BRD1535 bound structure does not reveal an analogous aromatic interaction with F346 (**Fig. 5D**, upper panel), potentially explaining why BRD1535 retains activity against the F346L mutant.

To determine whether BRD1535 might form transient π–π interactions with F346 that were not apparent in the static cryo-EM structure, we performed three independent 500 ns MD simulations of the BRD1535–EfpA complex (**Fig. 5E–F**). We monitored the centroid-to-centroid distances between the phenyl ring of F346 and each of the three aromatic rings of BRD1535 throughout the trajectories. The BRD1535 aromatic ring exhibiting the closest approach to F346 was further analyzed by jointly considering its centroid-to-centroid distance and interplanar angle relative to the F346 phenyl ring. Across all three simulations, we observed no configurations consistent with parallel π–π stacking (centroid-to-centroid distance <4.5nm and interplanar angle <23°) (**Fig. 5F**). Together, the structural, genetic and simulation data support distinct modes of interaction for BRD-9327 and BRD1535 with F346, providing a potential molecular explanation for the differential susceptibility of the F346L variant to the two inhibitors.

### BRD1535 binding induces localized conformational and lipid rearrangements in EfpA

EfpA is an essential protein in *Mtb* that has been implicated in lipid transport and cell wall homeostasis, although its physiological substrate and precise function remain incompletely understood. Previous structural studies proposed distinct mechanisms for EfpA inhibition by BRD-8000.3 and BRD-9327. BRD-8000.3 blocks a membrane-facing lipid-entry pathway while BRD-9327 binds in the exit tunnel, potentially interfering with the conformational changes required for substrate transport (12). To assess how BRD1535 might inhibit EfpA, we compared the cryo-EM structures of apo (PDB ID: 9BII) and the BRD1535–bound complex. The two structures were highly similar overall, with a global backbone root-mean-square deviation (RMSD) of 0.40 Å, indicating that inhibitor binding does not induce large-scale conformational changes in the transporter (**Fig. 6A**). Instead, localized conformational differences were observed within the transmembrane region surrounding the substrate exit tunnel occupied by BRD1535.

**Figure 6.**
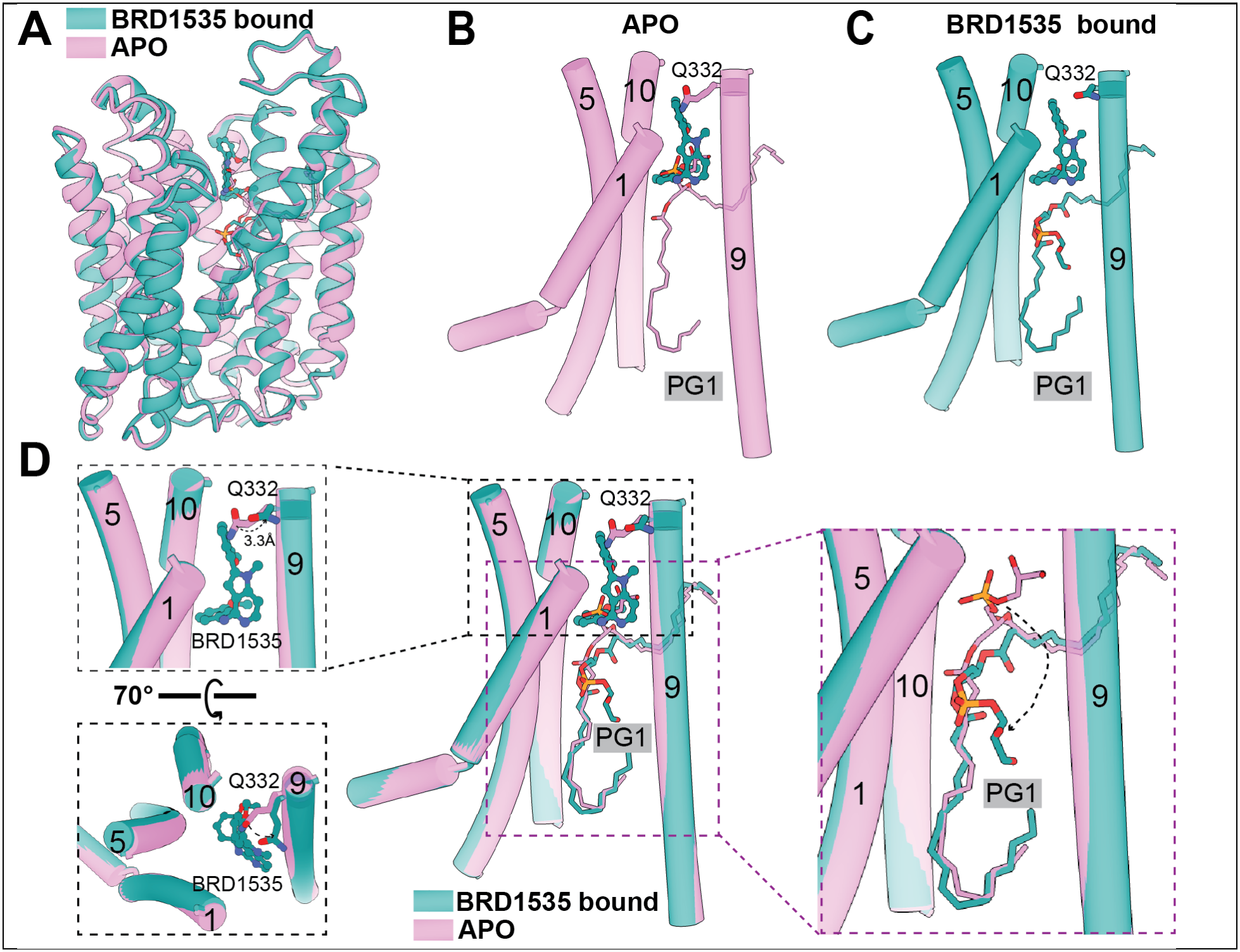
Conformational changes associated with BRD1535 binding and lipid rearrangement in EfpA. **(A)** Structural superposition of EfpA in the BRD1535–bound state (teal) and the apo state (pink), highlighting overall conformational differences upon inhibitor binding. BRD1535 is shown as sticks. **(B)** Close-up view of the apo structure focusing on transmembrane helices (TM) 1, 5, 9, and 10. The phosphatidylglycerol lipid PG1 is shown as sticks, positioned adjacent to TM9 and TM10, with residue Q332 indicated. PG1 head group and Q332 position occupy the BRD1535 binding site. **(C)** Corresponding view of the BRD1535–bound structure. Binding of BRD1535 induces rearrangement of Q332 (TM9) and PG1head group. Provide access to BRD1535 to its binding site. **(D)** Detailed comparisons of the BRD1535 binding pocket and lipid interactions. Insets provide enlarged views highlighting BRD1535 interactions near Q332, revealing an outward displacement of the Q332 side chain in the BRD1535–bound structure. Lower panel after rotating the structure 70° showing the top view between the apo (pink) and BRD1535–bound (teal) states. The rightmost panels emphasize changes in PG1 positioning and conformation accompanying inhibitor binding. Colored code for nitrogen (blue), oxygen (red), and phosphate (orange).

In the apo structure, a phosphatidylglycerol lipid (PG1) is resolved adjacent to TM9 and TM10, with its head group extending into the BRD1535 binding pocket. The side chain of Q332 on TM9 also projects inward toward this cavity, positioning both Q332 and the PG1 head group in a configuration that sterically overlaps with the inhibitor-binding site (**Fig. 6B**). In contrast, the BRD1535–bound structure exhibits a rearranged local environment that permits inhibitor accommodation (**Fig. 6C**). The Q332 side chain on TM9 rotates away from the central cavity while the PG1 head group undergoes repositioning, together vacating the pocket to create space for ligand binding (**Fig. 6D left panel)**. Together, these localized conformational and lipid rearrangements generate a ligand-accessible cavity along the substrate exit tunnel, supporting a model in which BRD1535 inhibits EfpA by occupying the substrate exit tunnel and disrupting the positioning and passage of lipid substrates rather than entirely displacing it or by inducing large scale conformational rearrangements.

## Discussion

Chemical-genetic profiling previously identified two structurally distinct EfpA inhibitors, BRD-8000.3 and BRD-9327 with different modes of inhibition and degrees of potency against wild-type *Mtb* (8, 9, 12). Here we demonstrate that PCL analysis of existing PROSPECT CGI profiles can recover additional EfpA-directed chemotypes without requiring additional screening campaigns. Using this approach, we identified BRD1535 which displays marked hypersensitization in the *efpA* hypomorph and has high-confidence PCL predictions implicating EfpA as the target. Importantly, related structural analogues could also be potentially mechanistically distinguished based on their CGI profiles, with 1535-2 and 1535-3 predicted to target EfpA while 1535-4, 1535-5 and 1535-6 predicted to act through alternative mechanisms. These findings highlight the utility of PROSPECT and PCL analysis not only for predicting compound mechanisms of action, but also for resolving mechanistic differences among structurally related compounds, distinguishing analogues that share a common target from those that act through alternative mechanisms.

Our structural and genetic findings reveal a similar, complementary level of mechanistic distinction even among compounds that target the same protein and occupying seemingly similar binding pockets. We show that while BRD1535 and BRD-9327 both bind in the EfpA substrate exit tunnel, they engage EfpA through slightly different molecular interactions, resulting in different K_D_ (BRD1535 ∼1.5 fold lower than BRD-9327). Despite occupying overlapping sites, BRD1535 and BRD-9327 differ in their susceptibility to resistance mutations, with BRD1535 retaining activity against F346L, in contrast to BRD-9327, consistent with structural and MD-simulation analyses showing that BRD1535 does not form the prominent π–π interaction with F346 observed for BRD-9327. These differences in binding interactions are accompanied by distinct structural effects that suggest different mechanisms of inhibition. While BRD-9327 induces large-scale conformational rearrangements in EfpA, potentially disrupting the conformational cycling required for lipid substrate transport, BRD1535 results in only local rearrangements in the binding pocket, including repositioning of Q332 and the head group of a bound phosphatidylglycerol lipid (PG1). These observations support a model in which BRD1535 could directly obstruct the substrate exit tunnel, preventing lipid substrate passage.

EfpA is an attractive antibacterial target because of its essentiality as an efflux transporter in *Mtb*, and its previously characterized role in antibiotic efflux. Although EfpA has been primarily studied for this latter contribution to antibiotic resistance, its physiologic function in cell wall homeostasis and lipid export, albeit less well characterized, could be equally important as a target for now antibiotics. Its inhibition therefore offers a dual benefit, impairing bacterial viability on its own while preventing the expulsion of co-administered antibiotics to increase their efficacy (8, 9, 12, 13). Meanwhile, we suggest that the availability of multiple structurally distinct inhibitors with different modes of action could be leveraged as chemical tools to better dissect the native function of EfpA. Inhibitors of EfpA that can prevent passage of substrates can be used to better define the lipid substrate profile of EfpA and the mechanism by which it moves lipids to the cell wall. Greater understanding of the substrates of EfpA and the effects of these inhibitors on transport could then guide further inhibitor discovery and development.

Together, these findings highlight the complementary value of CGI profiling, structural biology, and genetics in providing a detailed, mechanistically informed understanding of antibacterial activity to guide the discovery and development of novel inhibitors. We demonstrate that PROSPECT and PCL analysis can distinguish structurally related compounds with different molecular targets, while structural and genetic analyses can reveal distinct molecular interactions and modes of inhibition among compounds that bind the same target, even within overlapping binding pockets. By resolving mechanistic differences that would otherwise be obscured by apparent chemical or structural target engagement similarities, the integration of these approaches enables a more precise understanding of compound activity and resistance, thus providing a stronger foundation for the rational discovery and development of new antitubercular agents.

## Materials and methods

### EfpA expression and purification

Expression and purification of *Mtb* EfpA were performed following a previously established cryo-EM optimized workflow with minor adaptations (12). Briefly, the *efpA* gene (UniProt P9WJY4) was codon-optimized for *E. coli* expression and cloned into pET-28a(+), incorporating an N-terminal FLAG-tag and a C-terminal deca-histidine tag (10× His-tag). To facilitate cryo-EM alignment, the first 48 predicted disordered N-terminal residues were replaced with BRIL (apocytochrome b562 variant), and a stabilizing P171R mutation was introduced to improve fiducial ordering, as described previously (12). The BRIL-tagged EfpA construct was expressed in *E. coli* BL21(DE3) cells grown in terrific Broth and induced with IPTG at mid-log phase and harvested.

Harvested cells were suspended in chilled lysis buffer composed of 50 mM Tris-Cl (pH 8.0), 500 mM NaCl, DNase I, and one EDTA-free cOmplete protease inhibitor tablet (Roche). Cell disruption was carried out on ice by sonication, using alternating 1 s pulses and 1 s rests for a total of 3 min, repeated for five rounds. The resulting lysate was ultracentrifuged for 2 h at 112,967 × *g* to pellet the membranes, which were then frozen at −80 °C until needed. For solubilization, the membrane pellet was resuspended in chilled buffer at 15 mL per gram of membrane. This buffer contained 50 mM Tris-Cl (pH 7.5), 300 mM NaCl, 0.5% LMNG (2,2-didecylpropane-1,3-bis-β-D-maltopyranoside), 0.05% CHS (cholesteryl hemisuccinate), and protease inhibitor. The suspension was kept at 4 °C overnight. Insoluble material was pelleted by centrifugation (34,155 × *g*, 30 min, 4 °C), and the cleared supernatant was run through a 0.4 µm filter.

Imidazole was added to the filtered extract to a final concentration of 30 mM (pH 7.5), and the sample was loaded at 1.5 mL/min onto a 5 mL HisTrap HP column (Cytiva). Unbound and weakly bound proteins were removed with a thorough wash in Buffer A (50 mM Tris-Cl, pH 7.5; 300 mM NaCl; 0.01% LMNG; 0.001% CHS). Buffer A containing 30, 50, 80, and 120 mM imidazole was then applied in succession. EfpA was eluted in 20 mL of Buffer A with 300 mM imidazole. The eluate was concentrated in a 50 kDa-cutoff Amicon device and injected onto a Superdex 200 Increase 10/300 GL column (Cytiva) pre-equilibrated in Buffer A for size-exclusion chromatography. The EfpA-containing fractions were combined, concentrated, snap-frozen in liquid nitrogen, and stored at −80 °C.

### Anti-BRIL Fab and Nanobody Preparation

Anti-BRIL Fab (BAG2) and anti-Fab elbow nanobody (Nb41) were expressed and purified using previously described procedures (12). BAG2 Fab was produced in *E. coli* C43(DE3) cells using autoinduction media, followed by heat clarification and Protein L affinity purification. The Fab was polished by size-exclusion chromatography and stored frozen. Nb41 was expressed in *E. coli* BL21(DE3) cells as a His-tagged construct and purified by nickel affinity chromatography followed by size-exclusion chromatography. Purified Fab and nanobody were concentrated, flash frozen, and stored at −80 °C.

### Protein-ligand binding analysis

Protein-drug interactions were measured using microscale thermophoresis (MST) (9). Purified EfpA protein, expressed in *E. coli* and reconstituted into LMNG/CHS detergent micelles, was labeled with Red-tris-NTA dye (NanoTemper, MO-L018) in size exclusion buffer (0.01% LMNG, 0.001% CHS, 50 mM Tris pH 7.5, 300 mM NaCl) for 30 minutes at room temperature. Following fluorescent labeling, the protein was centrifuged for 10 minutes at 13,000 rpm to remove protein aggregates. Labeled EfpA, at a concentration of 100 nM, was incubated with BRD1535 from 5 µM to 175 µM or BRD-9327 from 5 µM to 400 µM for 30 minutes at room temperature. The samples were transferred to premium capillaries (NanoTemper, MO-K025) and analyzed using the Monolith NT.115 Pico instrument.

MST measurements were conducted at 25 °C with medium MST power (40%) in technical triplicate. The MO.Affinity Analysis software (v3.0.5) was used to fit the dose response curve with Hill Model to calculate the dissociation constant (K_D_) of BRD1535 and BRD-9327.

### Cryo-EM sample preparation and data collection

For cryo-EM analysis, BRIL tagged purified EfpA protein was combined with anti-BRIL Fab and anti-Fab elbow Nb at a molar ratio of 1:1.5:2, followed by incubation on ice for 1 hour. The mixture was then subjected to size-exclusion chromatography using a Superose 6 Increase 10/300 GL column pre-equilibrated in buffer containing 50 mM Tris-Cl (pH 7.5), 300 mM NaCl, and 0.02% GDN. Fractions containing the EfpA-Fab-Nb ternary complex were pooled based on their elution profile (***SI Appendix*, Fig. S1**). The purified complex was subsequently incubated with BRD1535 (final concentration 200 μM) on ice for 10 min. Cryo-EM grids (Quantifoil Au R1.2/1.3, 400 mesh; Electron Microscopy Sciences) were prepared by applying 4 μL aliquots of the sample (10 mg/mL protein with 200 μM BRD1535) using a Vitrobot Mark IV (FEI) set to 8°C and 100% humidity. Grids were blotted for 4.5 s before vitrification in liquid ethane.

Cryo-EM data acquisition was performed at UCSF on a Titan Krios microscope operating at 300 kV, equipped with a K3 Summit direct detector (Gatan). Using SerialEM v4.1 beta software, 14,241 movies were collected in counting mode at a nominal magnification of 105,000× (calibrated pixel size of 0.835 Å/pixel), with defocus values ranging from -1.0 to -2.0 μm. Each movie stack comprised 80 frames, yielding a cumulative electron dose of approximately 45 e⁻/Å².

### Cryo-EM data processing

Motion correction of raw movie files was conducted with UCSF MotionCor2v1.4.1 (15). Dose-weighted micrographs were import into cryoSPARC v4.2.1 and divided into three subsets (***SI Appendix*, Fig. S2**) to accelerate processing and manage computational memory requirements. Patch CTF estimation (multi-GPU) determined defocus parameters for these subsets and micrographs ≤4 Å were selected. All particle picking, extraction, classification, and refinement steps performed with cryoSPARC v4.2.1 (16).

Initially particles were picked by blob-based picking from a subset of 500 micrographs (***SI Appendix,* Fig. S2**) using minimum and maximum particle diameters of 100 Å and 180 Å. Particles were extracted at 4× binning with a 440-pixel box size and subjected to 2D classification. Template-based automated picking employed classes selected by visual inspection from this initial 2D classification. Extracted particles (440-pixel box, 4× binned) underwent iterative 2D classification with visual selection, followed by re-extraction without binning. Ab initio 3D reconstruction generated initial maps from unbinned particles (***SI Appendix,* Fig. S2**), which served as references for heterogeneous refinement. Classes selected after heterogeneous refinement based on visual evaluation were individually refined using non-uniform refinement with their corresponding maps. A focused mask centered on the transmembrane domain was created using cryoSPARC volume tools with a dilation radius of 7 and soft padding width of 14 (***SI Appendix,* Fig. S2**). This mask enabled local refinement to produce the final map. Data processing workflow and final EM map quality metrics are summarized in *SI Appendix*, Table S1.

### Model building and refinement

Model building began with the EfpA structure (PDB ID: 9BII) as the initial template. Rigid body docking and manual adjustments were conducted in COOT (17), followed by real-space refinement in Phenix (18, 19) using the final density map. Restraint files for BRD1535 and PG were created with Phenix eLBOW. The ligand-containing model was refined in real space by applying reference models and Ramachandran restraints for BRD1535. Final model statistics appear in *SI Appendix*, Table S1. All figures were generated using UCSF ChimeraX (20, 21).

### Strains and media

*Mycobacterium tuberculosis* H37Rv and hypomorphic derivatives were cultured in Middlebrook 7H9 medium supplemented with OADC, 0.05% Tween 80, and 10 mM sodium acetate. *M. marinum* M (ATCC BAA-835) was cultured in Middlebrook 7H9 medium supplemented with OADC, 0.05% Tween 80, and 0.2% (v/v) glycerol. Growth on solid medium used Middlebrook 7H10 supplemented with OADC and 0.2% glycerol. Hypomorphs were grown in medium supplemented with hygromycin (50 µg/mL) and streptomycin (20 µg/mL), and anhydrotetracycline (Atc) was added to a concentration of 500 ng/mL to repress the hypomorphic phenotype.

### PROSPECT screening and analysis

Chemical-genetic interaction profiling was performed using PROSPECT as previously described (8). To enable reference-based mechanism of action (MOA) inference, CGI profiles were compared to a curated reference collection (Figshare data deposition 10.6084/m9. 570 figshare.28373561) spanning 452 compounds and 71 MOAs and analyzed using Perturbagen CLass (PCL) analysis as described previously (11) and using code in MATLAB and R previously made available on Code Ocean (10.24433/CO.3013890.v1) and GitHub 574 (https://github.com/broadinstitute/Mtb_PROSPECT_PCL_analysis).

### Minimum Inhibitory Concentration (MIC) Determination

For MIC assays, small molecules were first diluted 2-fold in DMSO for an 8-point dose-response and then added to 96-well assay plates in 1 µL volumes, yielding a final DMSO concentration of 1.0 %. Rifampin (1 µM) and DMSO were used as onboard positive and negative growth controls.

An exponentially growing culture of *Mtb* or *M. marinum* was diluted to an OD_600_ of 0.0025, and 100 µL of this culture was transferred into 96 well plates preloaded with compound. For MICs of the EfpA hypomorph, the mid-log cultures were first washed twice in culture medium lacking ATc and antibiotics to induce proteolysis prior to transfer into assay plates. MIC plates were incubated for 7-10 days (*Mtb* H37Rv, *Mtb* resistant mutants, *M. marinum*, *M. marinum* resistant mutants) or 14 days (EfpA hypomorph). The duration of incubation was adjusted to account for the slow growth of hypomorphs, ensuring a comparable number of cell divisions throughout the assay. At the endpoint, 96-well plates were read on a SpectraMax plate reader at OD_600_ and data subsequently analyzed. To calculate the MIC, data were first normalized using DMSO and rifampin controls, and a 4-parameter nonlinear regression model was fit to the resulting data, with 90% inhibition used as the response threshold.

### Resistant Mutant Selection

Two independent single colony isolates of H37Rv (SC3 and SC11) were grown in parallel and used for isolation of resistant mutants for BRD1535 and 1535-2. Selection was done at 2 cell concentrations (3 x 10^8^ CFUs/mL and 2.5 x 10^6^ CFUs/mL) and 2 compound concentrations (2× and 4× the measured MIC). Colonies were picked into media containing 1× MIC and expanded. Genomic DNA was isolated using a Cetrimide-based protocol (22). Libraries were constructed using the NexTerra kit (Illumina) and sequenced on a NextSeq X instrument. Reads were aligned to NC_000962.3 and polymorphisms were identified using Pilon (23).

### Molecular dynamics simulations

All-atom molecular dynamics (MD) simulations were performed using GROMACS 2025 (24) to characterize the dynamics of the membrane-embedded EfpA–BRD1535 complex. The experimental cryo-EM structure of the EfpA–BRD1535 complex was used as the starting structure. Following system assembly, energy minimization was performed for 5,000 steps using the steepest-descent algorithm with harmonic positional restraints applied to the protein backbone, side chains, and lipid molecules. The system was subsequently equilibrated for 5 ns in the NVT ensemble at 303.15 K using the velocity-rescaling (v-rescale) thermostat. This was followed by three consecutive 10 ns NPT equilibration stages, during which positional restraints on the protein and lipids were progressively released. The system was then subjected to an additional 15 ns of unrestrained NPT equilibration at 1.0 bar using a semi-isotropic C-rescale barostat.

Three independent 500-ns production MD simulations were performed in the NPT ensemble. The temperature was maintained at 310 K using the Nosé–Hoover thermostat, and the pressure was maintained at 1.0 bar using a semi-isotropic Parrinello–Rahman barostat. Long-range electrostatic interactions were treated using the particle mesh Ewald (PME) method and van der Waals interactions were treated using a force-switching scheme between 1.0 and 1.2 nm. Covalent bonds were constrained using the LINCS algorithm, and a 4-fs integration time step was employed in conjunction with hydrogen mass repartitioning (HMR). Linear center-of-mass motion was removed throughout the production simulations.

## Data availability

The atomic coordinates for structure of BRD1535 bound EfpA is available in the Protein Data Bank with the accession codes PDB ID 9NEJ. The corresponding density map is available in the Electron Microscopy Data Bank with the accession codes EMD-49313.

## Author contributions

N.K.K., M.G., D.T.H. and R.M.S. conceived the project. N.K.K. and M.G. prepared the protein. M.G. and N.K.K. prepared EM grids, collected data and processed cryo-EM data. N.K.K., M.G. and D.J.S performed model building and refinement. D.J.S. performed the MST experiment. A.N.B and J.E.G. performed the PROSPECT analysis and PCL analysis. R.J.U performed MIC testing in *M. marinum* and *Mtb*. D.K.H performed chemical synthesis of compounds. S.G.B. and I.E. performed the MD-simulation analysis. All authors analyzed the results. N.K.K., D.S., R.J.U., S.G.B., I.E., M.G., J.E.G., D.T.H. and R.M.S. wrote the manuscript with contributions from all other authors.

## Acknowledgments

R.M.S. acknowledges funding from NIAID R01 AI187380 and from NIH NIGMS R35 GM146025. Support for M.G.’s work was provided through National Institute on Aging grant R00AG070271. Work performed by R.J.U. and D.K.H in D.T.H group was supported by the Bill and Melinda Gates Foundation. N.K.K. got support by Collins Medical Trust. D.J.S. acknowledge funding by NIGMS F32GM161083 grant. R.J.U. is an American Chemical Society Irving S. Sigal postdoctoral fellow. We are grateful to Anthony Kossiakoff for supplying the anti-BRIL Fab and its corresponding nanobody. Cryo-EM data collection at the UCSF cryo-EM facility was facilitated by D. P. Bulkley, G. Gilbert, and M. Harrington, with support from NIH grants S10OD020054, S10OD021741, and S10OD026881. This work was facilitated by the OHSU Biophysics Shared Resource Core (RRID: SCR_022744).

