## Supplementary material for "Discovery of BRD1535 as a novel EfpA inhibitor and molecular insight into its mechanism of inhibition in *Mycobacterium tuberculosis*": Figures

### Contribute equally

*Corresponding author
Meghna Gupta: **guptame@ohsu.edu**
Deborah T. Hung: **hung@molbio.mgh.harvard.edu**
Robert M. Stroud: **robertstroud111@gmail.com**

This PDF file includes Figures S1 to S4
Tables S1
SI Reference

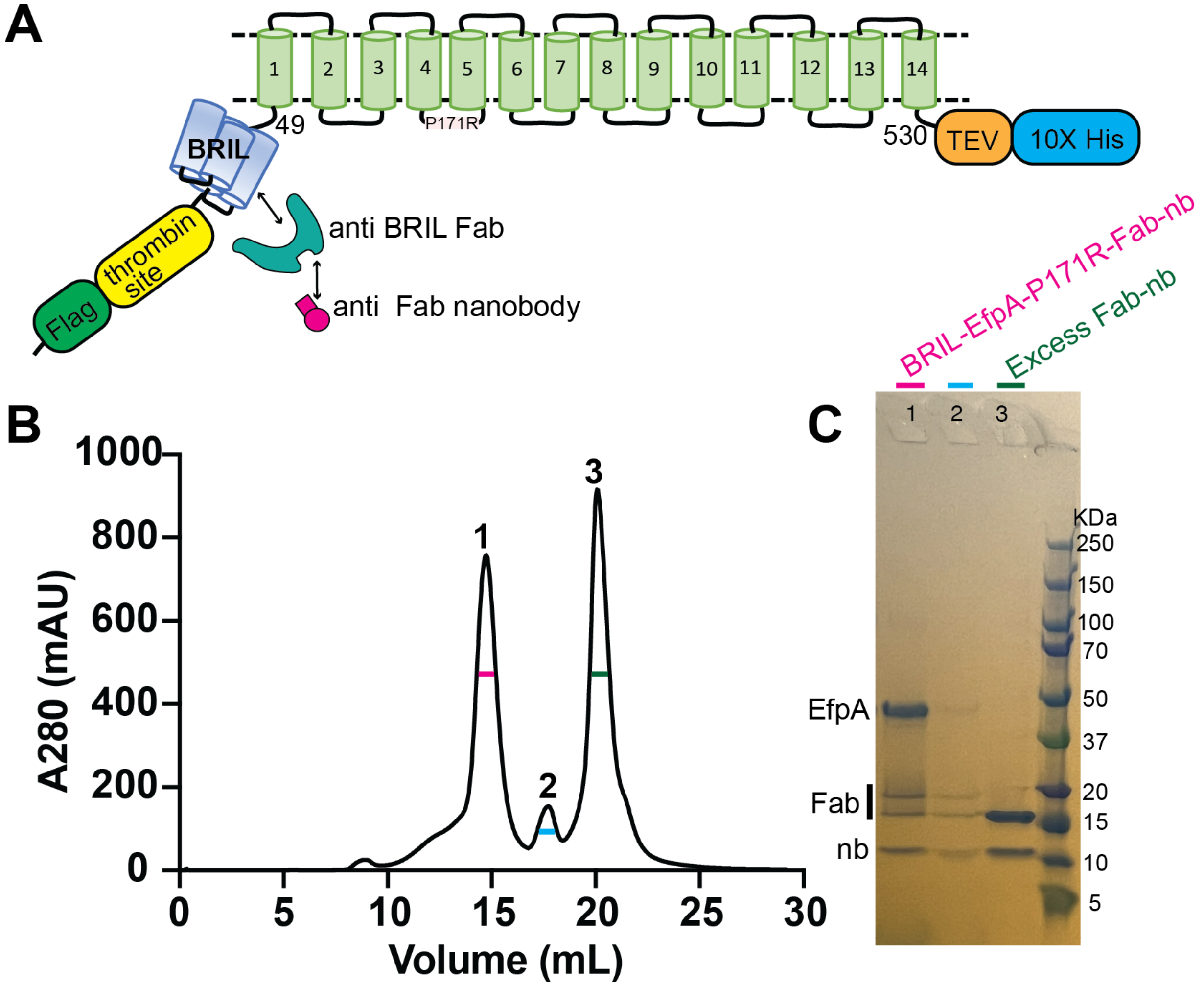

**Figure S1. EfpA construct design and purification. (A)** EfpA construct design, with an N-terminal FLAG tag followed by BRIL and a C-terminal His-tag. The strategy for forming a complex with an anti-BRIL Fab and an anti-Fab nanobody is shown. **(B)** Size-exclusion chromatography profile of the complex and **(C)** SDS-PAGE analysis of the purified EfpA/Fab/nb complex. Peak 1 was used for cryo-EM grid preparation.

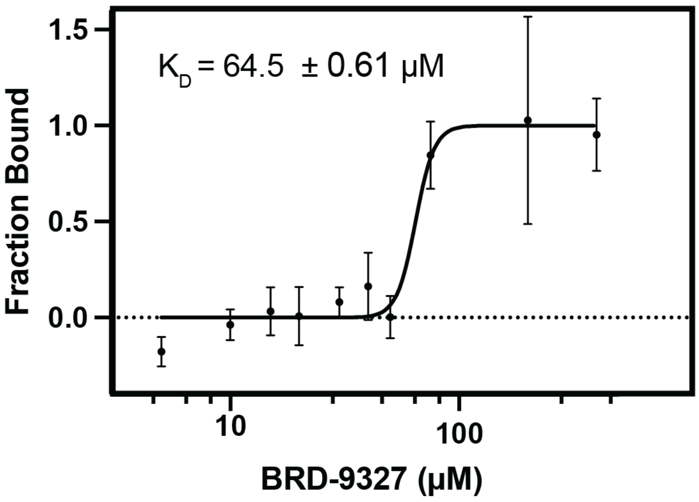

**Figure S2.** MST binding assay of BRD-9327 to purified EfpA showing $K_D$ =64.5 ± 0.61 µM, N=3, Data represents the mean ± SD.

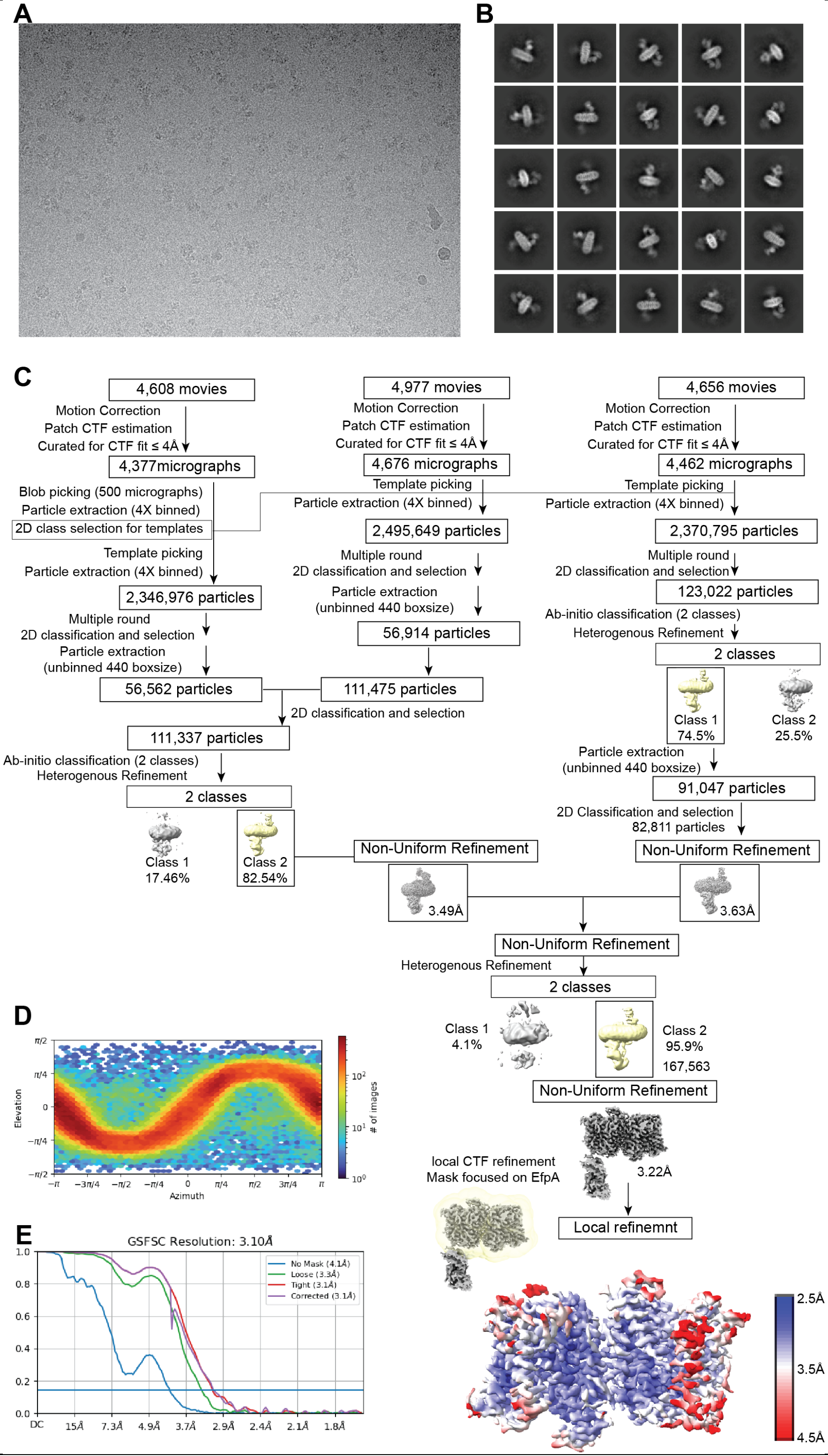

**Figure S3. Cryo-EM data processing workflow of BRD1535 bound EfpA. (A)** Representative micrograph image. **(B)** Representative 2D classes form unbinned particles. **(C)** Flowchart of 3D map generation and refinement in cryoSPARC v4.2.1 (1). Map colored by local resolution of the final map calculated using cryoSPARC. **(D)** Euler angle distribution of the particle images. **(E)** FSC curves showing gold standard resolution at 0.143.

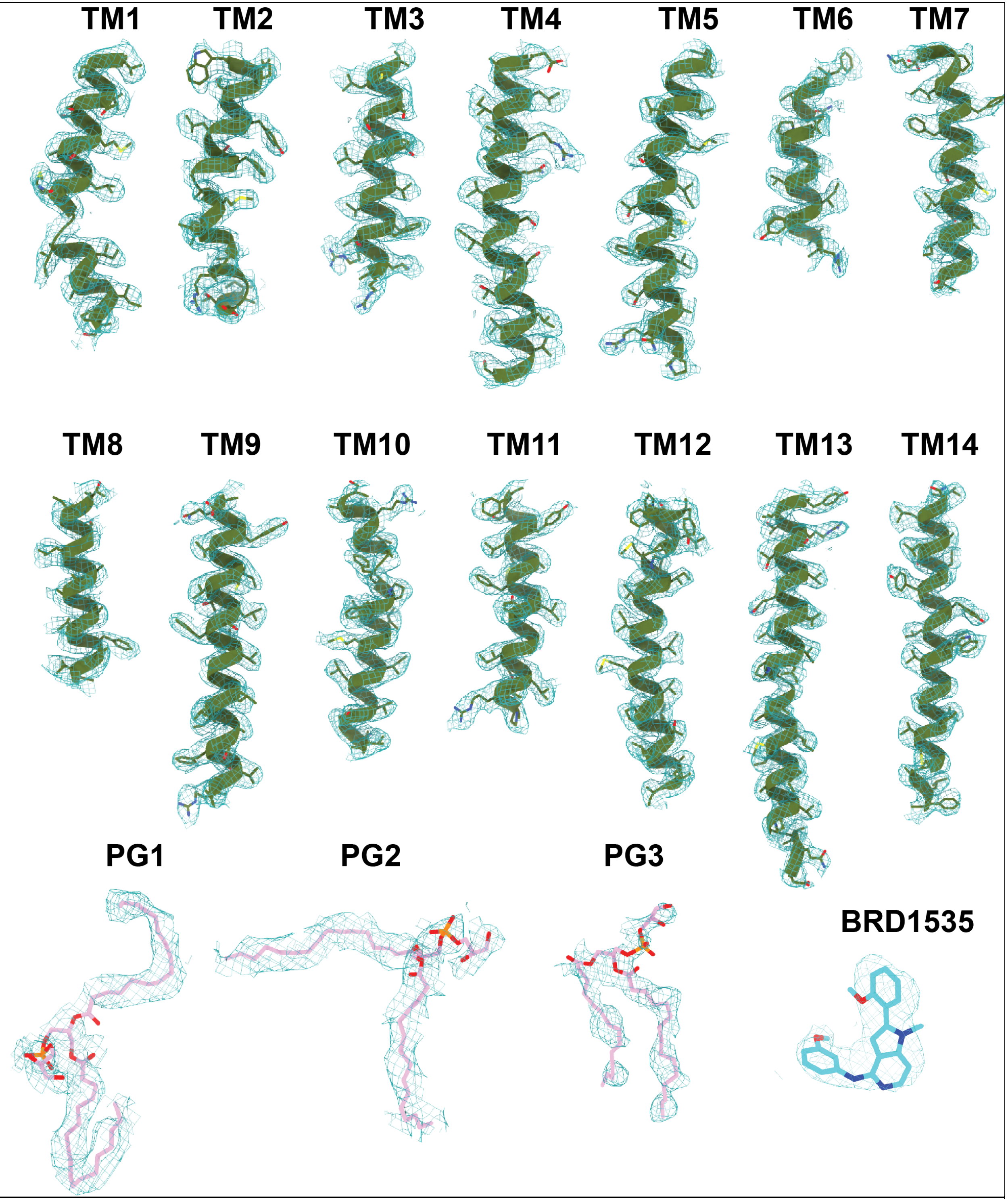

**Figure S4. Representative densities of BRD1535 bound EfpA.** EM densities for the transmembrane helices of EfpA, lipids and BRD1535 with the model built into it.

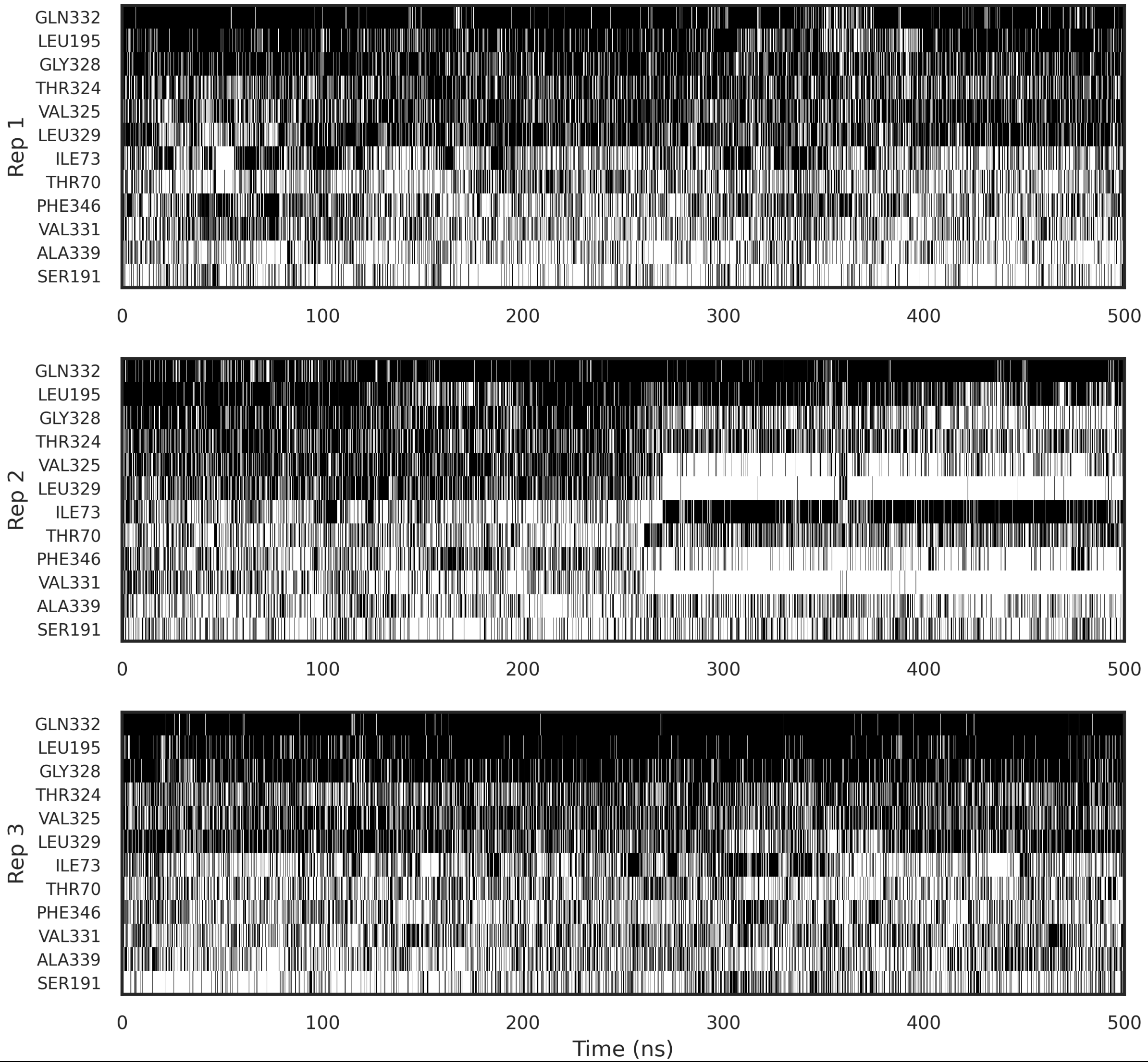

**Figure S5. MD simulation of BRD1535 interaction with EfpA.** Contact timelines for the top interacting binding pocket residues (ranked by mean overall contact probability) over the course of the simulation time (in nanoseconds) for replicate trajectories 1 through 3 (Rep 1, Rep 2, and Rep 3). Timelines are displayed as binary contact heatmaps (black shaded regions indicate active contact between the ligand and a specific residue, while white regions indicate no contact) plotted against simulation time. Individual panels represent separate replicates.

**Table S1:** Cryo-EM data collection, model building and validation statistics.

| | **BRD1535 bound EfpA**<br>(EMD-49313)<br>(PDB- 9NEJ) |
| --- | --- |
| **Data collection and processing** | |
| Magnification | 105,000x |
| Voltage (kV) | 300 |
| Electron exposure ($e–/Å^2$) | ~45 |
| Defocus range (μm) | -1.0 to -3.0 |
| Pixel size (Å) | 0.835 |
| Symmetry imposed | C1 |
| Micrographs (no.) | 13,941 |
| Final particle images (no.) | 167563 |
| Map resolution (Å)<br>(FSC=0.143) | 3.1 |
| **Refinement** | |
| Model-to-map $CC_{mask}$ | 0.80 |
| Model-to-map $CC_{box}$ | 0.55 |
| Model-to-map $CC_{peaks}$ | 0.51 |
| Model-to-map $CC_{volume}$ | 0.77 |
| Model-to-map- Mean CC for ligands | 0.65 |
| Model composition | |
| Non-hydrogen atoms | 7208 |
| Protein residues | 940 |
| Ligands | 2 |
| Lipids | 6 |
| *B* factors ($Å^2$) | |
| Iso/Aniso (#) | 7208/0 |
| Protein (min/max/mean) | 25.21/145.49/58.14 |
| Ligand/ Lipids (min/max/mean) | 27.72/122.39/67.94 |
| Bonds (RMSD) | |
| Length (Å) (# > 4σ) | 0.004 (0) |
| Angles (°) (# > 4σ) | 0.723 (0) |
| Validation | |
| MolProbity score | 1.25 |
| Clash score | 2.36 |
| Rotamers outliers (%) | 0.00 |
| Ramachandran plot | |
| Favored (%) | 96.47 |
| Allowed (%) | 3.53 |
| Disallowed (%) | 0.00 |
